# Composition and molecular state of colonic enteric neurons at half *Ret* dose and in a tumor-prone *Apc* background

**DOI:** 10.64898/2026.12.11.773097

**Authors:** Naisi Li, Brandon Nguyen, Alexandra M. Cheney, Edgar R. Fernandes, Neel Dey, Jhimmy Talbot

## Abstract

RET is the receptor for GDNF family ligands and is required to build the enteric nervous system (ENS). Its developmental requirement is dose-sensitive: complete loss and hypomorphic alleles expressing below half the normal dose cause colonic aganglionosis, and heterozygosity yields an ENS with normal ganglion numbers and subtype representation. In the adult intestine, RET is recurrently silenced in colorectal cancer, and whether *Ret* heterozygosity increases intestinal tumor burden in female mice carrying a germline truncating mutation in *Apc* (*Apc*^Min/+^), which develop multiple intestinal adenomas after loss of the remaining wild-type allele. Whether half-dose RET leaves a molecular change in the ENS that could precede this CRC development is unknown. Here we profiled colonic myenteric neurons by single-nucleus RNA sequencing in mice with single of combined heterozygous mutations for *Ret* or *Apc*^Min^ allele, before tumors are present. 6,511 neurons resolved into 18 subtypes spanning the five putative enteric neuron classes. *Ret* transcript was reduced approximately two-fold in both *Ret-*heterozygous mice, independent of the presence of the *Apc*^Min^ allele, without a change in *Apc*. Neuronal subtype composition, class proportions, and the excitatory-to-inhibitory motor neuron ratio were unchanged across genotypes and sexes, and pseudobulk testing called no gene other than Ret differentially expressed. Ret is therefore haplosufficient in the young adult colonic ENS, and the sex-biased tumor phenotype arises without a detectable early transcriptional signature in enteric neurons.

## Introduction

RET, a receptor tyrosine kinase, is the common signaling receptor for the glial cell line-derived neurotrophic factor (GDNF) family of ligands^1,2^. RET has a critical developmental role in building the enteric nervous system (ENS)^3^, the intrinsic network of neurons and glia that regulates intestinal motility and immune functions^4–6^. In humans, *RET* is the major gene underlying Hirschsprung disease (HSCR), a congenital aganglionosis of the distal bowel, driven by both rare heterozygous loss-of-function mutations in the coding region and common hypomorphic non-coding variants^7–13^. Vagal neural crest-derived progenitors express this receptor as they enter the foregut^2,14^, and GDNF secreted by the gut mesenchyme^15^ drives their proliferation, survival, and rostrocaudal migration along the bowel^16–18^. When RET signaling is lost, this colonizing wave arrests^17,19^, ENS progenitors fail to populate the distal gut, and those that remain die^20,21^, leaving aganglionic segments of intestine.

ENS development is sensitive to *Ret* gene dosage, but the consequences of reduced dosage are non-linear. In mice, complete loss of *Ret* abolishes enteric neurons distal to the stomach^15,19^. At around 50% of normal dose, mice with *Ret* heterozygosity form an ENS without aganglionosis or overt neuronal loss^16^, whereas hypomorphic alleles that drive expression below this level cause colonic aganglionosis^20,21^. A single functional *Ret* allele is therefore sufficient to build a structurally normal ENS, at least in terms of numbers and composition of main cellular groups, with the threshold for structural disease suggested to lie below it. Whether a 50% reduction in *Ret* dosage leaves any molecular signature on the ENS itself remains unknown.

Beyond development, RET is a proto-oncogene: germline gain-of-function mutations can cause neoplasias and somatic rearrangements cause carcinomas^1,22–24^. In the intestine the relationship is inverted. RET is recurrently silenced by promoter hypermethylation in colorectal cancer (CRC)^25^. Indeed, in CRC loss of RET expression marks tumor tissue and carries prognostic weight, consistent with a permissive rather than an oncogenic role in this epithelium^25,26^. Reduced RET expression may therefore be tolerated developmentally yet be consequential for gut homeostasis.

Previously, we observed in a mouse model of Wnt-driven CRC that *Ret* heterozygosity promotes a sex-biased increase in tumor formation by 12 weeks of age^27^. In this model, mice carrying a germline truncating mutation in *Apc* (*Apc*^Min/+^) develop multiple intestinal adenomas after loss of the remaining wild-type allele^28–31^. We found that *Ret*^+/KO^*Apc*^Min/+^ females had significantly greater tumor burden than *Ret*^+/KO^*Apc*^Min/+^ males, a phenomenon not seen in *Apc*^Min/+^ mice, which had equal distributions by sex^27^. *Ret* heterozygosity is thus not neutral once a second genetic lesion is present, which is the same logic that governs its developmental threshold^32–34^, now operating in the adult gut.

Given recent evidence that neurons can be critical participants in tumorigenesis^35–38^, we hypothesized that *Ret* heterozygosity could cause molecular alterations in the ENS that would then affect tumor burden in *Apc*^Min/+^ mice. *Ret* heterozygous mice (*Ret*^+/KO^) show no aganglionosis and no overt neuronal loss, but structural normality has been assessed largely by ganglion counts and subtype immunostaining, measures too coarse to exclude a molecular alteration. Advances in molecular phenotyping, like single-cell transcriptomics of the ENS, now make such a phenotype discoverable^39–42^.

Here, using single-nucleus RNA sequencing (snRNA-seq), we asked whether the ENS is altered first by *Ret* heterozygosity alone, and second by the additional presence of a heterozygous germline truncating mutation in *Apc*. Animals were examined at 8 weeks of age, before overt tumor burden, so that any change would precede rather than follow CRC. We observed a halving of *Ret* transcript in the ENS of *Ret*^+/KO^ mice, but no accompanying alterations in neural subtype composition or the overall ENS transcriptome. This suggests that half-normal RET dosage is therefore silent downstream of itself in the ENS, and the sex-biased tumor phenotype observed in *Ret*^+/KO^*Apc*^Min/+^ mice arises without a detectable early signature in enteric neurons.

## Results

### A hashed, nuclei-sorted atlas of the adult colonic ENS across four genotypes

To ask whether *Ret* dosage shapes the neuronal compartment of the adult ENS, we profiled the colonic neurons by single-nucleus RNA-seq. We used 40 eight-week-old mice spanning four genotypes: wild-type (WT), Ret heterozygous (*Ret*^+/KO^), *Apc*^Min/+^, and *Ret*^+/KO^*Apc*^Min/+^ (Fig. 1a and Sup. Fig 1a). We collected five females and five males in each group and pooled them into four samples per genotype, each a pool of two or three mice of the same sex, to increase nuclei recovery per sample. Colons were dissected, and the longitudinal muscle–myenteric plexus (LMMP) stripped and snap-frozen. We isolated nuclei and labeled them with an anti-HuC/D-AF647 antibody to mark neuronal nuclei and with a TotalSeq-B anti-nuclear pore protein (Nup107) ^43^ hashing antibody carrying two barcodes per nucleus: one identifying the individual pooled sample and one identifying the genetic group (Fig. 1a). We independently confirmed the specificity of the HuC/D antibody staining in mice carrying a pan-neuronal nuclear-gfp marker (*Actl6b*^*Cre*^*;Rosa26-*^*lsl-Sun1-sfGFP*^)^44,45^ colon, where GFP and HuC/D co-labeled nuclei in both the myenteric and submucosal plexus (Sup. Fig 1b). Sorting on HuC/D recovered around 1% of LMMP nuclei (Sup. Fig 1c). Of 22,995 nuclei called after ambient-RNA removal, 10,753 passed quality control and 10,266 of these carried an individual and a group barcode consistent with the hashing design, with 234 to 1,039 nuclei per hashed sample (Fig. 1b-d). The two-barcode design allows all pooled samples to share the same droplet-forming and sequencing lanes without confounding genotype with batch effects, and provides an internal check on demultiplexing. Since each group barcode corresponds by design to exactly two individual barcodes, a nucleus whose individual barcode fell outside its group’s expected pair was removed (4.3% of labeled nuclei). Both hashing barcode sets resolved cleanly: each group barcode comprised its two expected sample barcodes (median top-two purity 96%, minimum 92%) and the inferred pairing matched the experimental design for all eight groups. *Xist* (an X-linked gene) and *Uty* (a Y-linked gene) expression confirmed the sex assignment of every hashed sample independently of the animal metadata (Fig. 1e-f). Nuclei were not separated by sample on the UMAP and did not require integration or batch-correction. Final nuclei per genotype are shown (Fig. 1g). Marker-based annotation resolved four coarse populations: neurons (Elavl4, Tubb3, Phox2b, Ret, Chat, Nos1, Vip, Tac1), glia and neuroglial progenitors (Sox10, Plp1, S100b, Sox2), epithelial cells including enteroendocrine cells (Epcam, Cdh1, Vil1, Tph1, Chga), and a composite muscle/stroma/immune population spanning smooth muscle (Myh11, Acta2, Actg2, Des), interstitial cells of Cajal (Ano1), fibroblasts (Dcn, Col1a1), endothelium and lymphatics (Pecam1, Lyve1) and immune cells (Ptprc, Cd74, Cd3e) (Fig. 1h). As intended by the sort, neurons dominated the dataset (6,547 nuclei, ~63%), followed by epithelial and enteroendocrine cells (21%), immune/stromal/muscle cells (11%) and glia and neuroglial progenitors (5%) (Fig. 1h-i).

**Figure 1.**
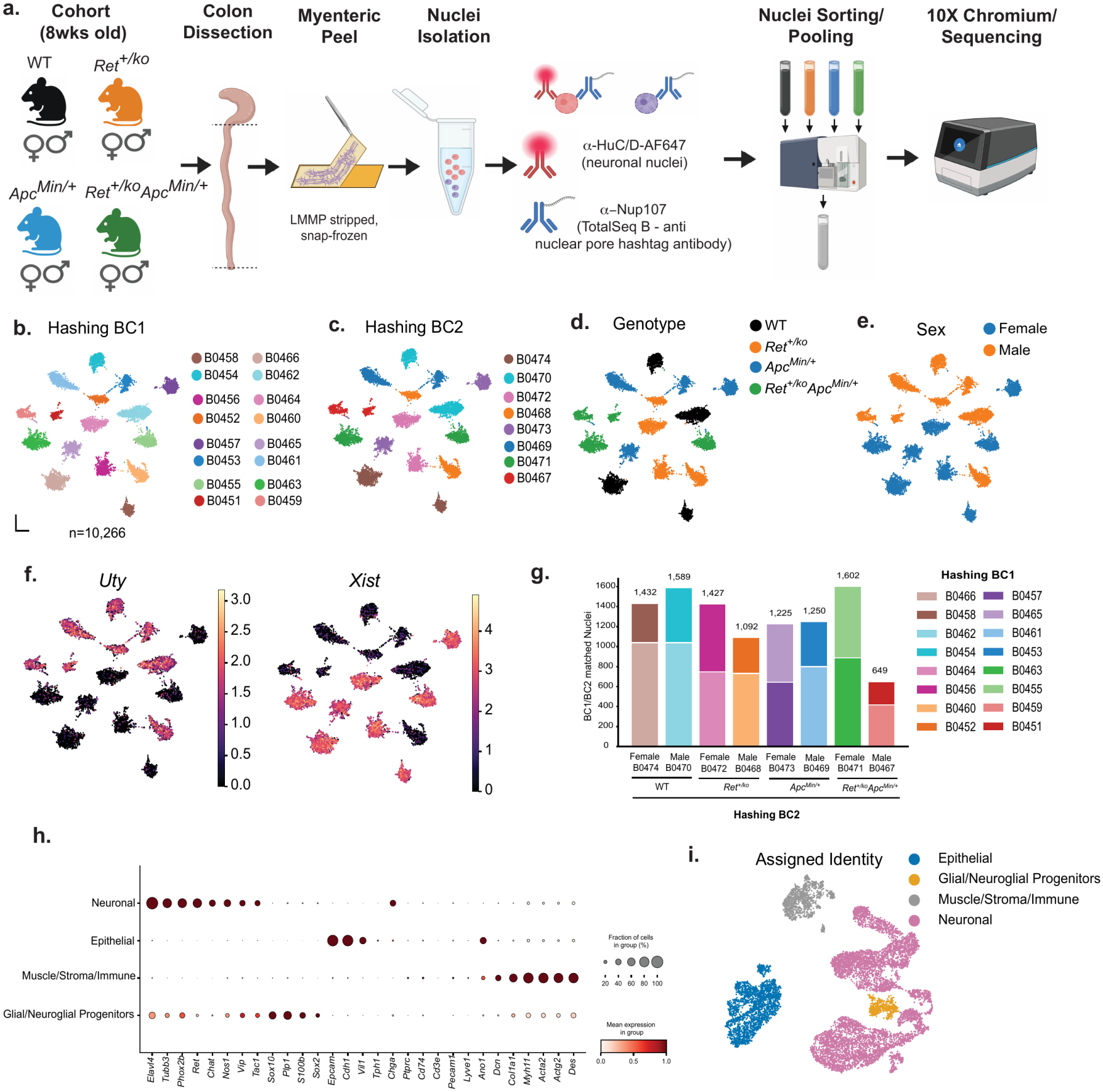
A dual-hashed, nuclei-sorted atlas of the adult colonic enteric nervous system across four genotypes. **(a)** Experimental design. Colons from eight-week-old wild-type, Ret^+/ko^, Apc^Min/+^ and Ret^+/ko^Apc^Min/+^ mice (five females and five males per genotype) were dissected, the longitudinal muscle–myenteric plexus (LMMP) stripped and snap-frozen, and nuclei isolated. Nuclei from two to three mice of the same genotype and sex were pooled into 16 samples and labelled with anti-HuC/D–AF647 to mark neuronal nuclei and with TotalSeq-B anti-Nup107 nuclear pore hashing antibodies carrying two barcodes per nucleus: one identifying the pooled sample (BC1) and one identifying the genotype × sex group (BC2). HuC/D^+^ nuclei from all 16 samples were sorted, pooled and processed together on a single 10x Chromium lane. **(b–f)** UMAP of centered-log-ratio–normalized hashtag counts (n = 10,266 nuclei with matched BC1 and BC2 barcodes), coloured by **(b)** the 16 individual sample barcodes (BC1, B0451–B0466), **(c)** the eight group barcodes (BC2, B0467–B0474), **(d)** genotype, **(e)** sex, and **(f)** expression of the Y-linked gene Uty and of Xist. Each barcode resolves as a discrete island, and each group barcode comprises exactly the two sample barcodes assigned to it by design. Sex inferred from Uty and Xist agreed with the recorded sex for all 16 samples. **(g)** Nuclei recovered per group barcode, stacked by the two contributing sample barcodes. Matched nuclei are those whose BC1 barcode is one of the two assigned by design to their BC2 barcode. Totals per genotype: 3,021 (WT), 2,519 (Ret^+/ko^), 2,475 (Apc^Min/+^) and 2,251 (Ret^+/ko^;Apc^Min/+^). **(h)** Expression of marker genes used to assign coarse populations. Dot size, fraction of nuclei in the group expressing the gene. Color, mean expression in the group (scaled 0–1). **(i)** UMAP of the gene expression data, a separate embedding from that in **(b-f)**, colored by assigned coarse identity: neuronal (6,547 nuclei, 64%), epithelial (2,119, 21%), muscle/stroma/immune (1,095, 11%) and glial/neuroglial progenitors (505, 5%).

### The RET pathway is expressed in most enteric neurons, and *Ret* is halved in *Ret*^+/KO^ neurons

Of 6,547 neuronal nuclei, one cluster of 36 low-complexity nuclei was removed on re-embedding (Methods) the remaining 6,511 nuclei (Sup. Fig 2a) resolved into 18 subtypes (Sup. Fig 2c) that mapped onto the five putative classes of the enteric nervous system^40^: putative excitatory motor neurons (PEMN), putative inhibitory motor neurons (PIMN), putative interneurons (PIN), putative sensory neurons (PSN) and putative secretomotor/vasodilator neurons (PSVN), usinsg some of the markers recently established by Tan *et al*. ^42^. PIMN (40.2%) and PEMN (31.7%) were the two largest classes (Fig. 2a-c). All 16 samples contributed to 17 of the 18 clusters; the smallest, PSN1 (37 nuclei, 0.6% of neurons), was absent from one wild-type and one Ret^+/KO^ sample. All clusters fell within the thresholds applied at filtering, and none showed the elevated mitochondrial fraction that marks damaged nuclei (Sup. Fig 2b). Variation in genes and counts detected between clusters therefore tracked subtype identity rather than sample of origin, and it could reflect differences in soma size and transcriptional output that distinguish enteric neuron classes. Across genotypes, by contrast, the median number of genes detected per nucleus differed, being highest in wild-type and lowest in Ret^+/KO^Apc^Min/+^ samples. Neuronal nuclei recovery was also lower in males than in females in all four genotypes (Sup. Fig 2c), with the male Ret^+/KO^Apc^Min/+^ group the smallest (388 nuclei; Sup. Fig 2a). The cohort was balanced by design, so this imbalance arose during nuclei recovery rather than in the animals sampled. We could not detect a difference in neuron numbers by directly counting cells in the tissue, suggesting it is technical rather than biological. Because nuclear depth was partly confounded with genotype, all genotype comparisons below were performed with depth as a covariate and repeated after depth-matched downsampling.

**Figure 2.**
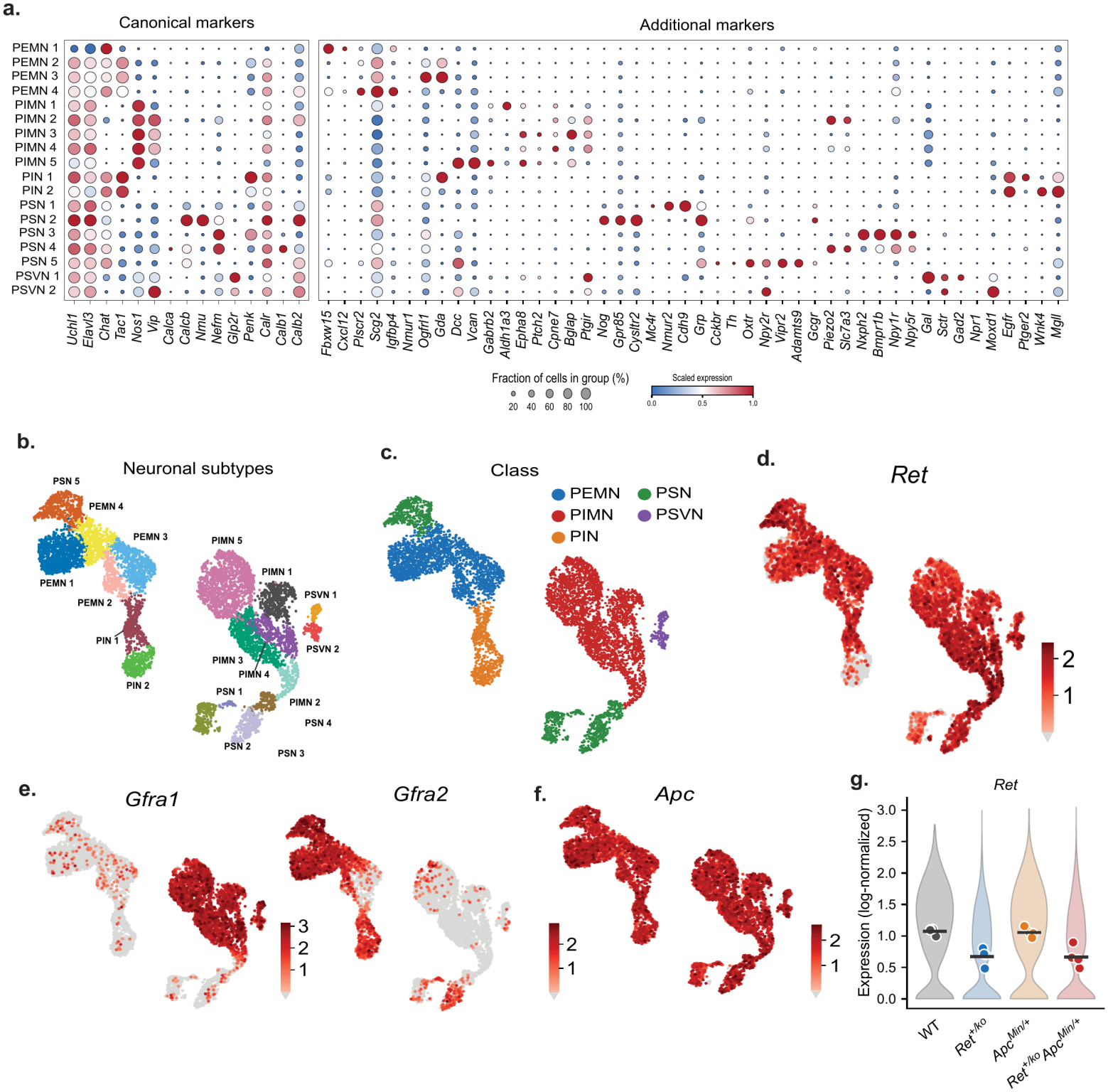
Eighteen enteric neuron subtypes resolve in the adult colonic myenteric plexus, and the RET pathway is broadly expressed. **(a)** Expression of canonical enteric neuron markers (left) and additional subtype-discriminating markers (right) across the 18 neuronal clusters. Dot size, fraction of nuclei in the cluster expressing the gene; color, scaled expression. **(b)** UMAP of the 6,511 neuronal nuclei colored by cluster and labeled by subtype. **(c)** The same embedding colored by canonical class: putative excitatory motor neurons (PEMN), putative inhibitory motor neurons (PIMN), putative interneurons (PIN), putative sensory neurons (PSN) and putative secretomotor/vasodilator neurons (PSVN). **(d-f)** Log-normalized expression on the neuronal UMAP of **(d)** Ret, **(e)** the co-receptors Gfra1 and Gfra2, and **(f)** Apc. **(g)** Ret expression by genotype; violins show all nuclei, points the per-sample means (n = 4 hashed samples per genotype) and horizontal bars the median.

*Ret* was broadly expressed across enteric neuron clusters, except in Wnk4^high^ PIN2; *Gfra1* and *Gfra2* were the dominant co-receptors, *Gfra4* was detected in only a few cells across clusters, and *Gfra3 was* virtually undetected (Fig 2d-e). We also observed a clear enrichment of *Gfra1* in nitrergic putative inhibitory motor neurons and putative secretomotor/vasodilator neurons and *Gfra2* in cholinergic putative excitatory motor neurons, interneurons and sensory neurons. *Apc* was expressed broadly and at comparable levels across all clusters, so no cluster is intrinsically more or less exposed to the *Apc*^Min^ allele (Fig. 2f). Apc transcript was not reduced in *Apc*^Min/+^ neurons, consistent with the *Apc*^Min^ allele being a truncating point mutation rather than a deletion^29^ (Sup. Fig 2d). On the other hand, *Ret* transcript was reduced approximately twofold in *Ret*^+/KO^ and *Ret*^+/KO^*Apc*^Min/+^ neurons relative to wild-type and *Apc*^Min/+^ mice (Fig. 2g). The reduction was uniform in *Ret* expressing clusters rather than cluster-specific (Sup. Fig 3a). So no neuron class absorbs the loss preferentially, and none is spared it in the absence of one copy of *Ret* or in mice also carrying the *Apc*^Min^ allele. Neither *Gfra1 nor Gfra2* changed in response to *Ret* reduction (Sup. Fig 2e), indicating that the half-dose is not compensated at the co-receptor expression level in the unchallenged ENS.

**Figure 3.**
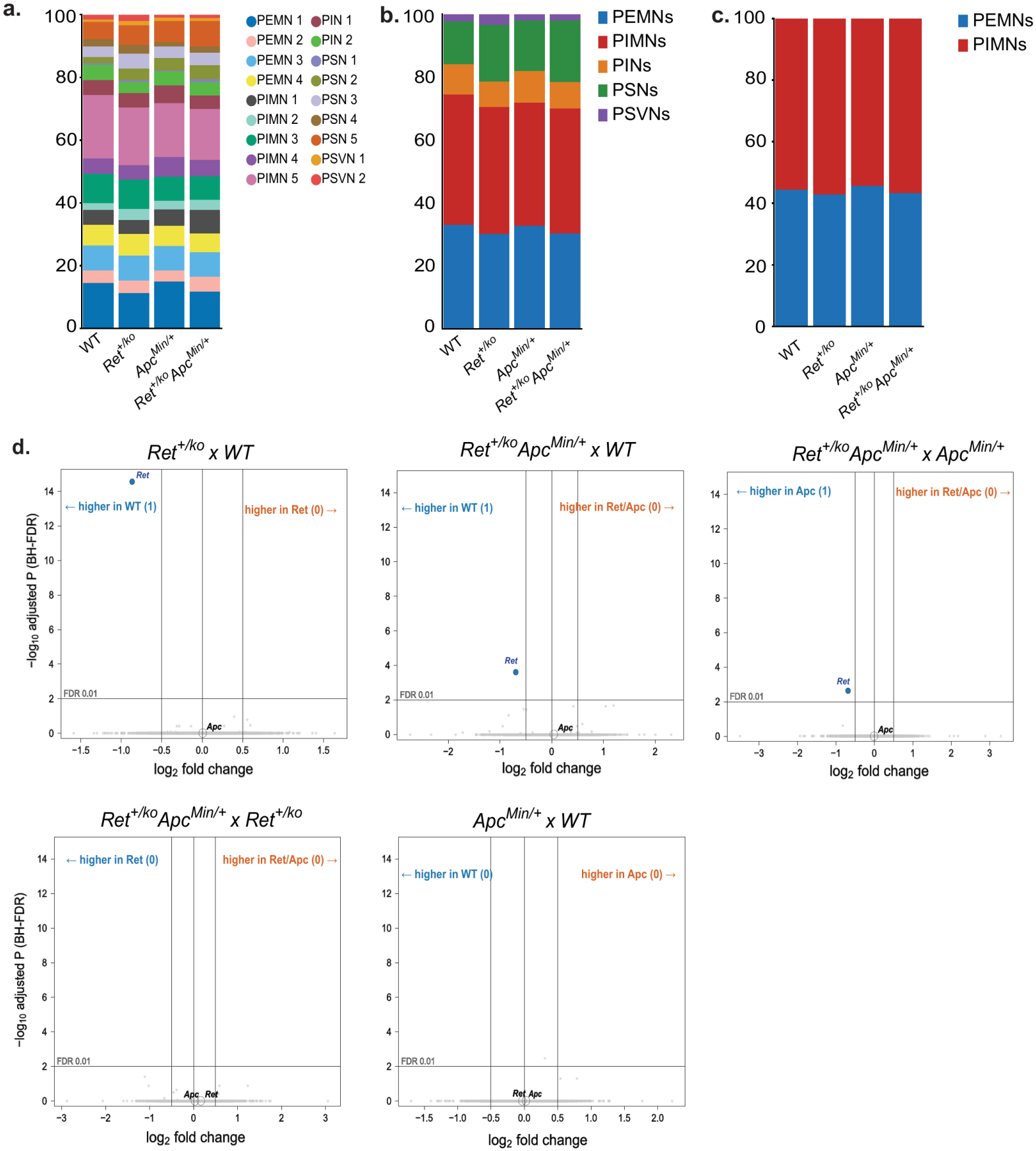
Neither Ret heterozygosity nor the ApcMin/+ allele alters enteric neuron composition or the neuronal transcriptome. **(a-c)** Neuronal composition by genotype, as the percentage of neuronal nuclei in **(a)** each of the 18 subtypes, **(b)** each of the five canonical classes, and **(c)** the excitatory-to-inhibitory motor neuron split. **(d)** Volcano plots of pseudobulk differential expression for the five genotype contrasts, with the hashed sample as the unit of replication (n = 4 versus 4). Horizontal line, FDR 0.01; vertical lines, the 1.3-fold effect-size threshold; the number of genes passing both thresholds in each direction is given above each panel. Ret is the only gene called in any contrast, and only where the genotypes differ in Ret allele dosage; Apc is labeled in every panel for reference.

### Neuronal subtype composition is not detectably altered by *Ret* heterozygosity or the *Apc*^Min^ *allele*

We asked whether genotype changed the proportions of the 18 neuronal clusters, treating each one of the four hashed samples as the replicate. Descriptively, composition was similar across the 18 ENS clusters, the five putative classes (excitatory and inhibitory motor neurons, interneurons, sensory neurons, and secretomotor/vasodilator neurons), and the cholinergic-to-nitrergic ratio (Fig. 3a-c, and Sup. Fig 3b-d). A PERMANOVA on centered-log-ratio-transformed per-sample compositions, with genotype labels permuted exhaustively across the eight samples (35 distinct partitions; minimum attainable p = 0.029), showed no shift in any contrast (R^2^ = 0.11, 0.08 and 0.16; p = 0.66, 0.77 and 0.37 for *Ret*^+/KO^, *Apc*^Min/+^ and *Ret*^+/KO^*Apc*^Min/+^ versus wild type, respectively). Composition was similar between sexes within each genotype, although with two samples per sex and genotype a sex-specific effect of genotype cannot be tested. Together these data indicate that neither *Ret* heterozygosity nor the *Apc*^Min^ allele, alone or in combination, has a detectable effect on ENS neuronal composition in young adult mice before visible neoplasia.

### Ret haploinsufficiency and *Apc*^Min/+^ produce no detectable transcriptional change in colonic enteric neurons beyond *Ret* gene dosage

We next asked whether neurons differ transcriptionally between genotypes. We compared pseudobulk expression between genotypes across all neurons, with sex and nuclear depth as covariates and a stringent threshold (FDR < 0.01, ≥ 1.3-fold; Methods). The genetically expected reduction of Ret was recovered in every contrast involving a *Ret*^+/KO^ allele (log2 −0.68 to −0.87, ≈0.55–0.62-fold) and was absent in *Ret*^+/KO^*Apc*^Min/+^ versus *Ret*^+/KO^ (Fig. 3d), confirming that the design detects a known twofold effect. Beyond *Ret*, no gene reached significance in *Ret*^+/KO^ neurons versus wild type, in *Ret*^+/KO^*Apc*^Min/+^ versus wild type, or in either comparison between mutant genotypes. These data therefore exclude pooled expression changes of 1.3-fold or more, but not smaller ones. We conclude that, at eight weeks, the colonic enteric neuron transcriptome is largely resilient to Ret haploinsufficiency, to *Apc*^Min/+^, and to their combination.

## Discussion

We set out to determine whether reduced Ret dosage leaves a molecular mark on the adult colonic ENS in an environment where mice also carry an *Apc*^Min^ allele. We find that it does not. Ret transcript is reduced approximately twofold in Ret^+/KO^ neurons, uniformly across every cluster in which it is expressed, and this reduction is neither offset by upregulation of the remaining allele nor accompanied by changes in Gfra1, Gfra2 or Apc, although it is unknown if it can be compensated at the protein level. In contrast, neuronal composition, the representation of all 18 neuronal subtypes, the excitatory-to-inhibitory motor neuron ratio, and the pseudobulk transcriptome are indistinguishable between genotypes, in both sexes and irrespective of the Apc^Min^ allele. At 8 weeks, the ENS of a Ret^+/KO^ mouse is similar to wild-type ENS, transcriptionally, expressing half as much Ret. Ret heterozygosity is not affecting the adult colonic enteric nervous system prior to oncogenesis.

This sits comfortably with emerging evidence that the adult requirement for RET lies outside enteric neurons. Deleting Ret from adult enteric neurons leaves gastrointestinal motility intact, whereas deleting it from the adult intestinal epithelium impairs it^46^, relocating RET’s adult physiological role to the epithelial compartment. Human studies point to the same conclusion: RET is recurrently silenced by promoter hypermethylation in colorectal cancer, an epithelial event with prognostic significance^25,26^. If adult neuronal demand for RET signaling is low, halving neuronal Ret would not be expected to perturb neuronal identity or state. By extension, the sex-biased tumor burden we previously reported in Ret^+/KO^Apc^Min/+^ mice^27^ likely initiates in the epithelium rather than the ENS. *Apc* was broadly and highly expressed across every enteric neuron cluster even though the canonical Wnt components it acts on are not (data not shown), implying a function in these neurons that a transcriptional readout would not report^47,48^.

*Ret* expression is uneven across subtypes and absent from Wnk4-high PIN2, so not all enteric neurons experience the same proportional reduction, even though the reduction is uniform wherever *Ret* is expressed. These data argue against a cell-autonomous interaction between Ret and Apc dosage in enteric neurons at this age. They cannot, however, address a non-cell-autonomous interaction in which transformed epithelium acts on the ENS, since at eight weeks there is no transformed epithelium to provide that signal. However, our approach’s sensitivity is demonstrated by the reduction of Ret in heterozygous mice. Moreover, other design features contribute directly to confidence in the results. Our dual-hashing barcodes carried both individual and genotype identity, so all samples shared sequencing lanes and neither genotype nor sex was confounded with batch effects. Nuclei did not separate by sample and no integration or batch correction was applied, so no transformation was imposed that could have absorbed a genuine genotype effect. We confirmed sex assignment from Xist and Y-linked gene expression independently of animal metadata, and differences of the magnitude we sought would have been visible had they existed.

Several limitations bound this conclusion. Single-nucleus RNA sequencing reports steady-state nuclear transcript abundance and is blind to properties most likely to carry a subtle neuronal phenotype^49^, such as excitability, connectivity, projection density, and neurotransmitter release. Sampling is restricted to the colonic longitudinal muscle–myenteric plexus^41^ at a single pre-tumor age, and does not address the submucosal plexus, other intestinal regions, or later timepoints. Pooling two to three animals per sample was necessary for neuronal recovery but confines sex-stratified comparisons to a descriptive level, and 6,511 neuronal nuclei provide limited power for the rarest subtypes. The absence of broad transcriptional change is nonetheless informative: with a validated twofold positive control and a defined detection floor, these data indicate that heterozygous Ret loss and the Apc^Min^ allele do not reprogram colonic enteric neurons at the population level, and that any effect is small, restricted to subpopulations, or both. In sum, *Ret* is haplosufficient for the adult colonic enteric nervous system. Whether it is equally so for the epithelium and at later ages, where its loss cooperates with Apc^Min^ to bias tumor burden by sex, is where the phenotype must now be sought.

## METHODS

### Mice

All procedures were approved by the Institutional Animal Care and Use Committee of the Fred Hutchinson Cancer Center. *Ret*^+/KO^ and *Apc*^Min/+^ (C57BL/6J-*Apc*^Min^/J, JAX #002020) mice were maintained on a C57BL/6J background and intercrossed to generate wild-type, *Ret*^+/KO^, *Apc*^Min/+^ and *Ret*^+/KO^*Apc*^Min/+^ littermates. *Actl6b*^*Cre*^ (JAX #027826)^44^ and *Rosa26-*^*lsl-Sun1-sfGFP*^ (JAX #021039)^45^ and crossed to generate the *Actl6b*^*Cre*^;*Rosa26-*^*lsl-Sun1-sfGFP*^ mice. We genotyped mice by PCR to detect the Cre transgene. Mice were housed under specific-pathogen-free conditions on a [12 h] light–dark cycle with *ad libitum* access to chow diet and water. Forty mice (eight weeks old; five females and five males per genotype) were used for 10 X genomics single-nucleus RNA sequencing.

### Tissue collection and LMMP isolation

Mice were euthanized by CO_2_ asphyxiation and colons were removed immediately and flushed with ice-cold PBS. Colons were opened longitudinally, pinned mucosa-side down, and the longitudinal muscle–myenteric plexus (LMMP) was stripped from the underlying circular muscle under a dissecting microscope. LMMP preparations were snap-frozen in liquid nitrogen and stored at −80 °C until nuclei isolation.

### Nuclei isolation, antibody staining and hashing

Frozen LMMP tissue from two to three mice of the same genotype and sex was pooled per sample, yielding 16 pooled samples (four pools per genotype, two per sex within each genotype). Nuclei were isolated as previously described^50^, with modifications. Frozen tissue was crushed in foil packets on a pre-chilled metal block and kept frozen until nuclei isolation. Nuclei were isolated in lysis buffer (1× PBS-hypotonic solution (3.91 mM Na_2_HPO_4_, 2.78 mM NaH_2_PO_4_·H_2_O, 2.04 mM KH_2_PO_4_, 2.68 mM KCl, 10.3 mM NaCl), 622 mM sucrose, 21 mM MgCl_2_, 1 mM CaCl_2_, 0.03% v/v Tween-20) prepared in DEPC-treated water, then filtered through a 40 µm strainer, with remnant tissue coaxed through using a syringe plunger and the filter rinsed once more with lysis buffer. Nuclei were washed once in resuspension buffer (1× Dulbecco’s PBS (DPBS), 21 mM MgCl_2_, 1 mM CaCl_2_, 1% w/v BSA) prepared in DEPC-treated water. Nuclei were stained in resuspension buffer with DAPI (Sigma, cat# D9542, 1 µg/mL), an anti-HuC/D–AF647 antibody (clone EPR19098, Abcam, cat# ab237235, 1:200) to label neuronal nuclei, and two TotalSeq-B anti-Nup107 hashing antibodies (BioLegend, 1:150 each): one carrying an individual barcode (B0451–B0466) identifying the pooled sample and one carrying a group barcode (B0467–B0474) identifying the genotype × sex group, so that every nucleus received both. Staining was performed on ice for 30 min, flicking the tubes gently every 5 min; resuspension buffer was then added to dilute unbound antibody and samples were transferred to fresh tubes. Nuclei were centrifuged (300 g, 5 min, 4 °C) and resuspended in nuclei suspension buffer (NSB: 1× DPBS, 21 mM MgCl_2_, 1 mM CaCl_2_, 1% w/v BSA, 2% v/v SUPERase·In RNase inhibitor (Invitrogen, cat# AM2696). DAPI^+^HuC/D^+^ singlet nuclei were sorted on a BD FACSymphony S6 using the gating strategy shown (Sup. Fig 1c), recovering ~1% of DAPI^+^ singlets into NSB. All available HuC/D^+^ nuclei were taken from each sample, and the 16 samples were pooled as recovered, without normalizing nuclei numbers between samples; pooled nuclei were centrifuged (500 g, 5 min, 4 °C), resuspended in NSB and taken immediately for library preparation.

### Immunofluorescence staining for neurons in mouse colon

*Actl6b*^*Cre*^;*Rosa26-*^*lsl-Sun1-sfGFP*^ mice were used to determine efficiency of HuC/D antibody labeling. Mice were euthanized by CO_2_ asphyxiation and colons were removed immediately and flushed with ice-cold PBS. Colons were opened longitudinally along the mesenteric border. 0.5 cm long pieces from proximal, middle, and distal colon were cut and immediately pinned flat mucosal side up and fixed in 4% paraformaldehyde for 1-2 hours at room temperature. Tissue was then placed in 25% BD Cytofix/Cytoperm (BD Biosciences, cat# 51-2090KZ) in 1x DPBS overnight at 4°C. Tissue was then blocked for 8 hours at room temperature with gentle shaking in blocking buffer (10% normal donkey serum, 1% BSA, 0.1% Triton X-100, in 1x DPBS) with Fc Block (Tonbo Biosciences, cat# 70-0161-M001, 1:100). Tissues were incubated in blocking buffer with anti-HuC/D–AF647 antibody (clone EPR19098, Abcam, cat# AB237235, 1:500) and anti-GFP-DyLight488 (Rockland, cat# 600-141-215, 1:500) for 48 hours in the dark at 37°C with gentle shaking. Tissues were then washed in 1x DPBS 3 times for 1 hour each. Tissues were coverslipped serosa side up on Superfrost Plus microscope slides in ProLong Glass antifade mountant. Imaging was performed on a Leica STELLARIS 8 confocal microscope.

### Library preparation and sequencing

Pooled, sorted neuronal nuclei from all 16 hashed samples were loaded into a single well of a Chromium GEM-X 3’ chip (10x Genomics, PN 2001097). Approximately 40,000 nuclei were loaded, targeting a recovery of 22,000. Gene expression and feature barcode libraries were prepared according to the 10x Genomics Chromium GEM-X Single Cell 3’ v4 with Feature Barcode Technology protocol (10x Genomics, CG000732, Rev B) and sequenced on an Illumina NovaSeq X Plus System to a total of 1.26 billion read pairs, 623.8 million for the gene expression library and 639.8 million for the feature barcode library. Cell Ranger multi called 20,051 cells, with a mean of 31,112 gene expression reads and 31,907 antibody capture reads per cell. Gene expression sequencing saturation was 45.2%, with a median of 5,135 UMI and 2,482 genes detected per nuclei and 27,194 genes detected in total; 56.7% of reads mapped confidently to the transcriptome and 81.2% of confidently mapped reads were in nuclei, with 27.4% of confidently mapped reads in intronic regions as expected for nuclei. For the feature barcode library, 93.9% of reads were antibody reads, 98.1% of barcodes were valid, and the median antibody UMI count was 8,106 per nuclei. Because both hashing barcodes were carried within a single pooled run, neither genotype nor sex is confounded with library preparation or sequencing batch.

### Alignment and ambient RNA removal

Gene expression and antibody capture libraries were processed jointly with Cell Ranger multi (v10.0.0, 10x Genomics), aligning reads to the 10x Genomics mouse reference GRCm39 (refdata-gex-GRCm39-2024-A, GENCODE vM32 annotation), which yielded 33,696 genes and 24 antibody capture features. Ambient RNA was removed from the raw feature–barcode matrix with CellBender^51^ remove-background (v0.3.0; 22,000 expected cells, 23,000 total droplets included, target false-positive rate 0.01, 150 epochs), which called 22,995 nuclei and removed 18.0% of counts from nucleus-containing droplets. The denoised count matrix was used for all downstream analyses.

### Quality control

Barcodes with fewer than 100 denoised UMIs were discarded. Nuclei were retained with total UMI counts between 1,000 and 20,000, at least 500 detected genes, and fewer than 15% mitochondrial counts. Genes detected in fewer than 10 nuclei were removed. Doublets were identified with Scrublet^52^ (Scanpy^53^ implementation, default parameters) and removed (2,292 nuclei, 17.6%). Mitochondrial and ribosomal (*Rps*/*Rpl*) genes were excluded from the gene universe. Sex-linked genes (*Xist, Gm13305, Tsix, Eif2s3y, Ddx3y, Uty, Kdm5d, Kdm6a*) were also excluded, as they are a dominant source of between-sample variance and are uninformative for *Ret* or *Apc*; their raw counts were retained separately so that sex assignment could be verified independently of animal metadata, and the genes were restored to the final object after clustering (excluded from feature selection and dimensionality reduction). After quality control, 10,753 nuclei were retained.

### Hashtag demultiplexing and concordance filtering

Antibody capture counts were normalized (center-log-ratio or CLR) with a pseudocount of 1. A *k*-nearest-neighbor graph was built directly on the CLR values (*k* = 15 for the 16 individual barcodes, *k* = 10 for the 8 group barcodes), embedded with UMAP (min_dist 0.5, spread 1.0) and clustered with Leiden^54^ (resolution 0.3 and 0.2, respectively), giving one cluster per barcode in each case; each cluster was assigned to the barcode with the highest mean signal. Because every nucleus carries both an individual and a group barcode, the two calls provide an internal check on demultiplexing. Each group barcode was confirmed to comprise its two expected individual barcodes (median top-two purity 96.2%, minimum 91.6%), and the data-derived pairing matched the experimental design for all eight groups. A nucleus was retained when its individual barcode was one of the two assigned by design to its group barcode. Nuclei failing this criterion, expected to comprise cross-sample multiplets and nuclei dominated by ambient hashtag signal, were removed (4.3% of labelled nuclei), leaving 10,266 nuclei (234–1,039 per hashed sample). This check resolves only mismatches that cross group boundaries; multiplets formed between the two samples sharing a group barcode are invisible to it and are addressed by Scrublet. Sex was confirmed for every hashed sample by comparing *Xist* with summed Y-linked (*Ddx3y, Uty, Eif2s3y, Kdm5d*) counts per million, independently of animal metadata; all 16 samples agreed with the recorded sex.

### Normalization, dimensionality reduction and clustering

Counts were normalized to 10,000 per nucleus and log1p-transformed. The 2,000 most highly variable genes were selected with the seurat_v3 flavor on raw counts. Principal component analysis was performed on log-normalized counts restricted to highly variable genes (50 components, arpack solver). A neighborhood graph was built on the first 50 principal components (*k* = 15), embedded with UMAP (min_dist 0.8, spread 1.0) and clustered with Leiden (igraph flavor, 2 iterations, undirected, resolution 0.4), yielding 17 clusters. Nuclei did not separate by hashed sample in the embedding, and no integration or batch correction was applied to the primary object. All steps used random_state = 0.

Coarse populations were annotated by marker expression (Fig. 1h): neurons (Elavl4, Tubb3, Phox2b, Ret, Chat, Nos1, Vip, Tac1), glia and neuroglial progenitors (Sox10, Plp1, S100b, Sox2), and epithelial cells (Epcam, Cdh1, Vil1), within which enteroendocrine cells were identified by Tph1 and Chga. All remaining non-neural, non-epithelial nuclei were assigned to a single muscle/stroma/immune category comprising smooth muscle (Myh11, Acta2, Actg2, Des), interstitial cells of Cajal (Ano1), fibroblasts (Dcn, Col1a1), endothelial and lymphatic endothelial cells (Pecam1, Lyve1) and immune cells (Ptprc, Cd74, Cd3e). These were grouped because none was the object of this study and, following the HuC/D sort, each was represented by too few nuclei to analyse separately. Neurons (6,547 nuclei) were re-embedded independently of the whole-tissue embedding (highly variable genes by the seurat_v3 method on raw counts, sex genes excluded; 50 PCs; *k* = 15). A first pass (2,000 variable genes, Leiden resolution 0.6, 15 clusters) identified one cluster of 36 nuclei with low complexity (median 958 genes, 1,600 UMIs) and high mitochondrial fraction (10.5%), which was removed (12, 9, 11 and 4 nuclei from WT, *Ret*^+/KO^, *Apc*^Min/+^ and *Ret*^+/KO^*Apc*^Min/+^ samples). The remaining 6,511 nuclei were re-processed (2,500 variable genes, 50 PCs, k = 15, Leiden resolution 1.0, UMAP min_dist 0.6), yielding 18 clusters, which were renumbered by adjacency on the UMAP and grouped into five putative functional classes (excitatory motor, inhibitory motor, interneuron, sensory, and secretomotor/vasodilator). Clusters were annotated against the adult mouse ENS atlas of Tan et al. [22] (7,640 Smart-seq2 neurons, 19 types, all intestinal regions and conditions) by three independent approaches, none of which used our cluster labels: (i) scoring of reference-derived marker genes (Wilcoxon, FDR < 0.01, ln fold change ≥ 1, detected in ≥ 40%; top six per type); (ii) a reference-trained logistic-regression classifier combined with a 15-nearest-neighbor vote in the reference principal-component space over 2,000 shared variable genes, keeping a label only when both agreed at probability ≥ 0.5 (five-fold cross-validated accuracy in the reference 0.867; 83.6% of nuclei assigned); and (iii) Harmony^55^ integration of reference cells and our nuclei in a shared principal-component space (2,000 genes, 50 PCs, theta = 2.0 on dataset identity). Each nucleus took the majority label of its 15 nearest reference cells (91.9% of nuclei labelled; 94.1% agreement with approach ii where both assigned a type). Each cluster was named by the class and subtype held by the majority of its nuclei under approach (iii), numbered within class in the order of the reference types. After inspection, two clusters with the same reference identity (PIMN Dcc-hi; 534 and 651 nuclei) were merged, and one cluster containing both secretomotor/vasodilator types (159 nuclei) was sub-clustered at Leiden resolution 0.2 into PSVN Gal-hi (67) and PSVN Npr1-hi (92), giving 18 final clusters. Cluster markers were defined by Wilcoxon test against all other neurons (FDR < 0.01, log2 fold change ≥ 1, detected in ≥ 25% of the cluster).

### Composition analysis

Cluster proportions were computed per hashtagged sample for the 18 neuronal clusters and the five putative classes, with the sample (a pool of two to three mice of one genotype and sex) as the unit of replication (n = 4 versus 4 per contrast). Compositional shift was tested by PERMANOVA on centered-log-ratio-transformed per-sample proportions (pseudocount of half a nucleus per sample before the log transform; Aitchison distance; pseudo-F statistic), with exact p-values from exhaustive enumeration of all 35 distinct partitions of the eight samples into two groups of four (minimum attainable p = 0.029). Permutation restricted to within sex (18 partitions; minimum attainable p = 0.056) was run as a check. With two samples per sex and genotype, sex-by-genotype interactions were not testable.

### Differential expression

We performed differential expression analysis on pseudobulk profiles to preserve the hashed sample (a pool of two to three mice) as the unit of replication. Raw counts were summed within each hashed sample, giving four pseudobulk profiles per genotype (each comprising two to three mice), and genes were filtered with filterByExpr^56^. Testing used PyDESeq2^57,58^ with a TREAT-style threshold of 1.3-fold^59^ and shrunken log_2_ fold changes, cross-checked with limma-voom^60,61^. The design was ~ sex + depth + genotype, where depth is the z-scored median number of genes detected per nucleus; depth differed between genotypes (highest in wild-type, lowest in *Ret*^+/KO^;*Ac*^Min/+^) and is partly collinear with genotype, so this model is conservative (the *Ret* control moved from −0.83 to −0.70 log2 in *Ret*^+/KO^*Apc*^Min/+^ versus wild type, within tolerance). As sensitivity analyses, the same contrasts were fitted without the depth term and after downsampling every nucleus to a common UMI depth before pseudobulking; genes were considered robust only if significant under all three models. Genes were called at Benjamini–Hochberg FDR < 0.01 with a minimum shrunken effect of 1.3-fold (|log2FC| ≥ 0.38). Every differential expression run was subject to prespecified gates before being reported: recovery of the *Ret* control at the fold change expected from allele dosage (log2 −0.88 ± 0.45 in contrasts carrying one *Ret*^+/KO^ allele; 0 ± 0.3 in *Ret*^+/KO^*Apc*^Min/+^ versus *Ret*^+/KO^), a ceiling on [day-zero effects — define], sample completeness, uniformity of the p-value distribution, a minimum yield, and a floor of 20 nuclei per tested group. Runs failing any gate were not emitted. For each contrast returning no significant genes, the minimum detectable effect size was computed and is reported in place of a p-value. To locate pooled changes, each pooled fold change was decomposed into per-cluster contributions (cluster share of the gene’s counts × abundance change × within-cluster expression change), and pooled hits were re-tested after excluding clusters below 5% of neurons. Concordance between sexes and across individual samples was assessed on per-sample log2 CPM.

### Software

Sequencing data were processed with Cell Ranger multi (10x Genomics; version as stated above), CellBender and Scrublet as described. All downstream analyses were performed in Python 3.11.14 using scanpy 1.11.5, anndata 0.12.6, numpy 2.3.5, pandas 3.0.5, scipy 1.16.3, pydeseq2 0.5.4, statsmodels 0.14.6, scikit-learn 1.7.2, matplotlib 3.10.8, adjustText 1.4.0 and h5py 3.15.1; reference annotation used harmonypy for Harmony integration and scikit-learn for the logistic-regression classifier. Claude Fable 5.1 and Opus 5 (Anthropic) were used to assist with writing analysis code and with editing the text of this manuscript; all code, analyses and text were reviewed, verified and approved by the authors, who take full responsibility for the content.

## Acknowledgements

We thank the members of the Talbot and Dey laboratories for discussions and comments on the manuscript. We thank the Fred Hutch Comparative Medicine staff for animal care. This work was supported by the NIH/NIAID (DP2AI171145 and P01AI198881) and Kenneth Rainin Foundation (J.T.), and NIH/CIC (U54CA274374) (N.D.). A.C. is a Washington Research Foundation (WRF) Postdoctoral Fellow. E.F. is supported by the UW Cystic Fibrosis Foundation. Additional support was provided by NIH P30 CA015704 of the Fred Hutch/University of Washington/Seattle Children’s Cancer Consortium, which includes the Genomics & Bioinformatics Shared Resource (RRID:SCR_022606), Comparative Medicine Shared Resource (RRID:SCR_022610), Experimental Histopathology Core Facility (RRID:SCR_022612), and Flow Cytometry Core Facility (RRID:SCR_022613). The authors would also like to acknowledge the scientific services staff at Fred Hutch. The content is solely the responsibility of the authors and does not necessarily represent the official views of the National Institutes of Health.

## Supplementary Figure Legends

**Supplementary Figure 1.**
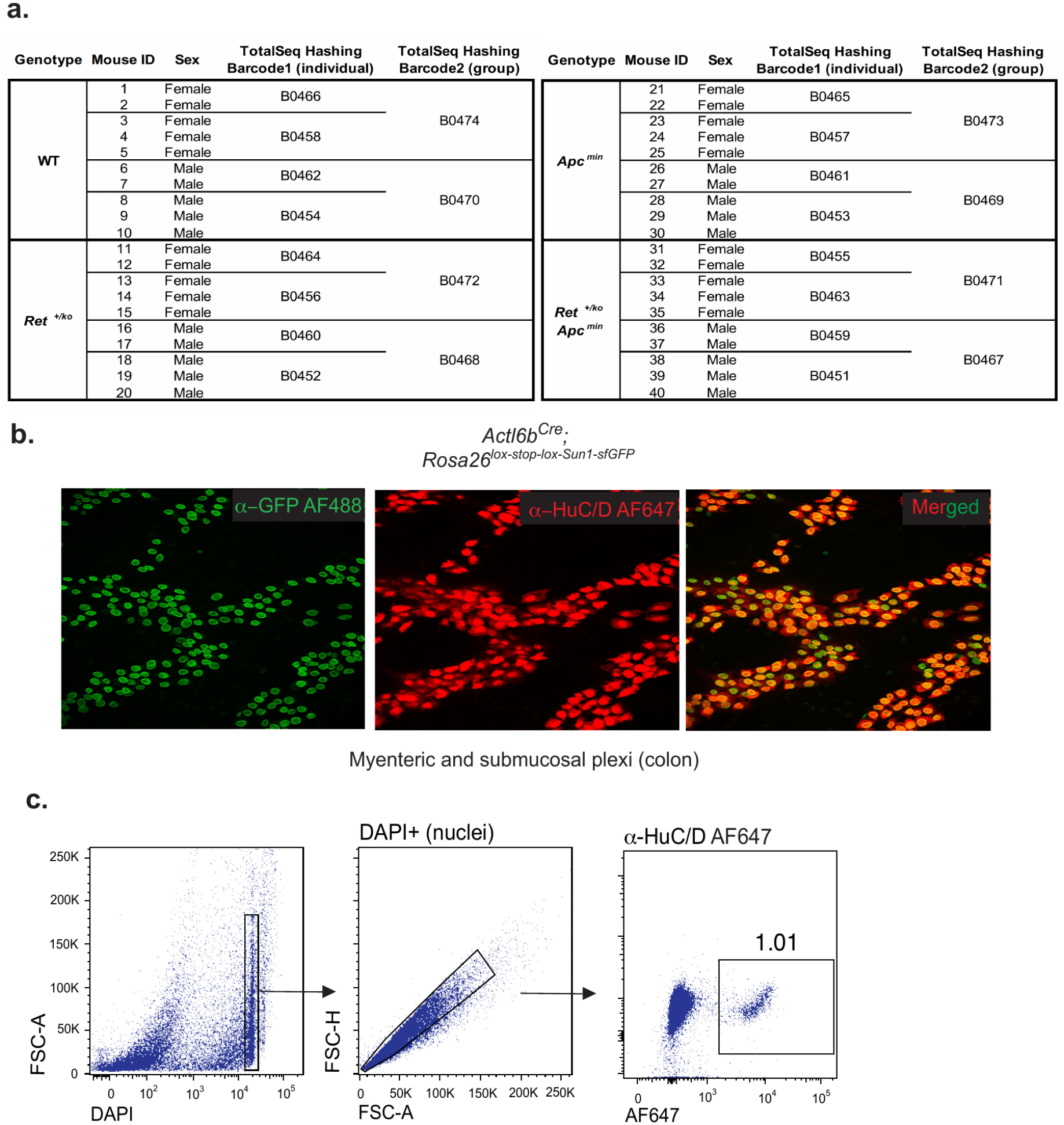
Cohort and hashing design, validation of HuC/D as a neuronal nuclear marker, and the nuclei sorting strategy. **(a)** Cohort and hashing design. Forty mice (ten per genotype, five females and five males) were assigned to 16 pools of two or three animals of the same genotype and sex. Each pool received one TotalSeq-B individual hashing barcode (BC1, B0451–B0466) and each genotype × sex group received one group barcode (BC2, B0467–B0474), so that every nucleus carries both. Each group barcode corresponds by design to exactly two individual barcodes; this pairing defines the matched criterion applied in Fig. 1b–g. **(b)** Validation of anti-HuC/D as a neuronal nuclear marker in wholemount colon from Actl6b^Cre^;Rosa26^lox-stop-lox-Sun1-sfGFP^ mice, in which sfGFP is targeted to the nuclear envelope of all neurons. Anti-GFP (AF488, left), anti-HuC/D (AF647, center) and merged (right); myenteric and submucosal plexuses. GFP^+^ nuclei were HuC/D^+^ in both plexuses. **(c)** Gating strategy for nuclei sorting of the mice used in the study. DAPI^+^ events were gated from the LMMP nuclei preparation (left), and singlets were selected on FSC-H versus FSC-A (center left). HuC/D–AF647^+^ nuclei were gated inside DAPI^+^ singlets; HuC/D^+^ nuclei represented 1.01% of all cells.

**Supplementary Figure 2.**
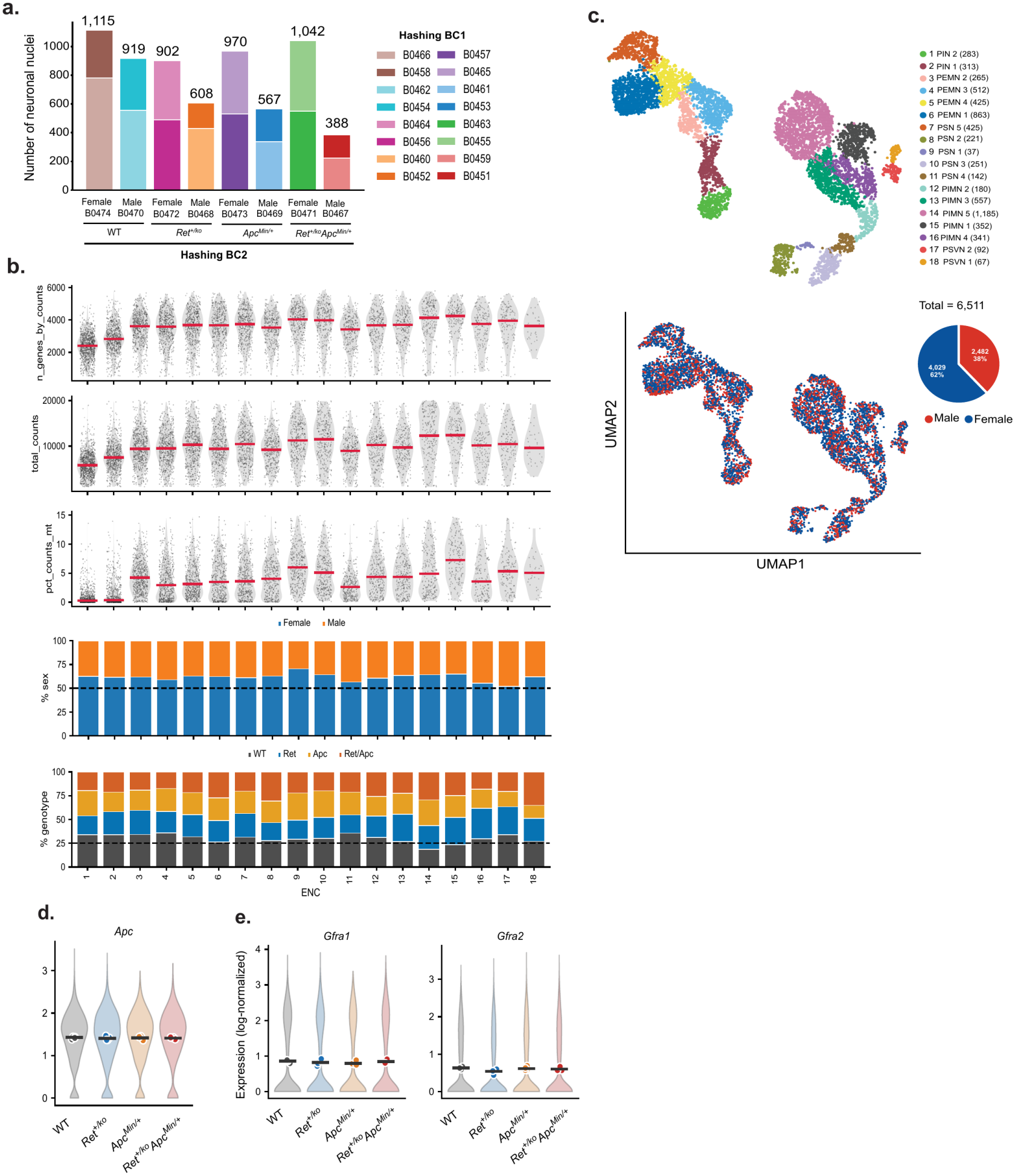
Neuronal nuclei recovered, cluster quality metrics, subtype identity and pathway expression by genotype. **(a)** Neuronal nuclei retained for analysis per group barcode, stacked by the two contributing sample barcodes (n = 6,511, after removal of 36 low-complexity nuclei; Methods). Counts per genotype: 2,034 (WT), 1,510 (*Ret*^+/ko^), 1,537 (*Apc*^Min/+^) and 1,430 (*Ret*^+/ko^*Apc*^Min/+^). Fewer neuronal nuclei were recovered from males than from females in every genotype, with the *Ret*^+/ko^*Apc*^Min/+^ male group the smallest (388 nuclei). **(b)** Quality metrics and sample representation across the 18 enteric neuron clusters (ENC 1–18). Top three rows: genes detected per nucleus, total UMI counts and percentage of mitochondrial counts; grey violins show the distribution across all nuclei in each cluster with individual nuclei overlaid, red lines mark the median. Bottom two rows: percentage of each cluster’s nuclei contributed by female and male samples and by each genotype. Dashed lines mark the dataset-wide proportion (61.9% female; 31.2% WT). All 18 clusters contained nuclei of both sexes and of all four genotypes. **(c)** Top, UMAP of the 6,511 neuronal nuclei colored by cluster; the key gives the correspondence between cluster number (ENC 1-18), subtype name and the number of nuclei in each cluster. Bottom, the same embedding colored by sex, with the composition of the dataset alongside; female and male nuclei are intermixed throughout the embedding, with no sex-restricted cluster. Of 6,511 nuclei, 4,029 were female (62%) and 2,482 male (38%). The cohort was balanced by design (five females and five males per genotype); the imbalance in the final dataset reflects lower nuclei recovery from male samples at sorting, not the design. **(d)** Apc expression by genotype; violins show all nuclei, points the per-sample means and horizontal bars the median. Apc transcript is not reduced in ApcMin/+ nuclei, consistent with the Min allele being a truncating point mutation rather than a deletion. **(e)** Gfra1 and Gfra2 expression by genotype, plotted as in **(d)**. Neither co-receptor changes in response to reduced Ret dose.

**Supplementary Figure 3.**
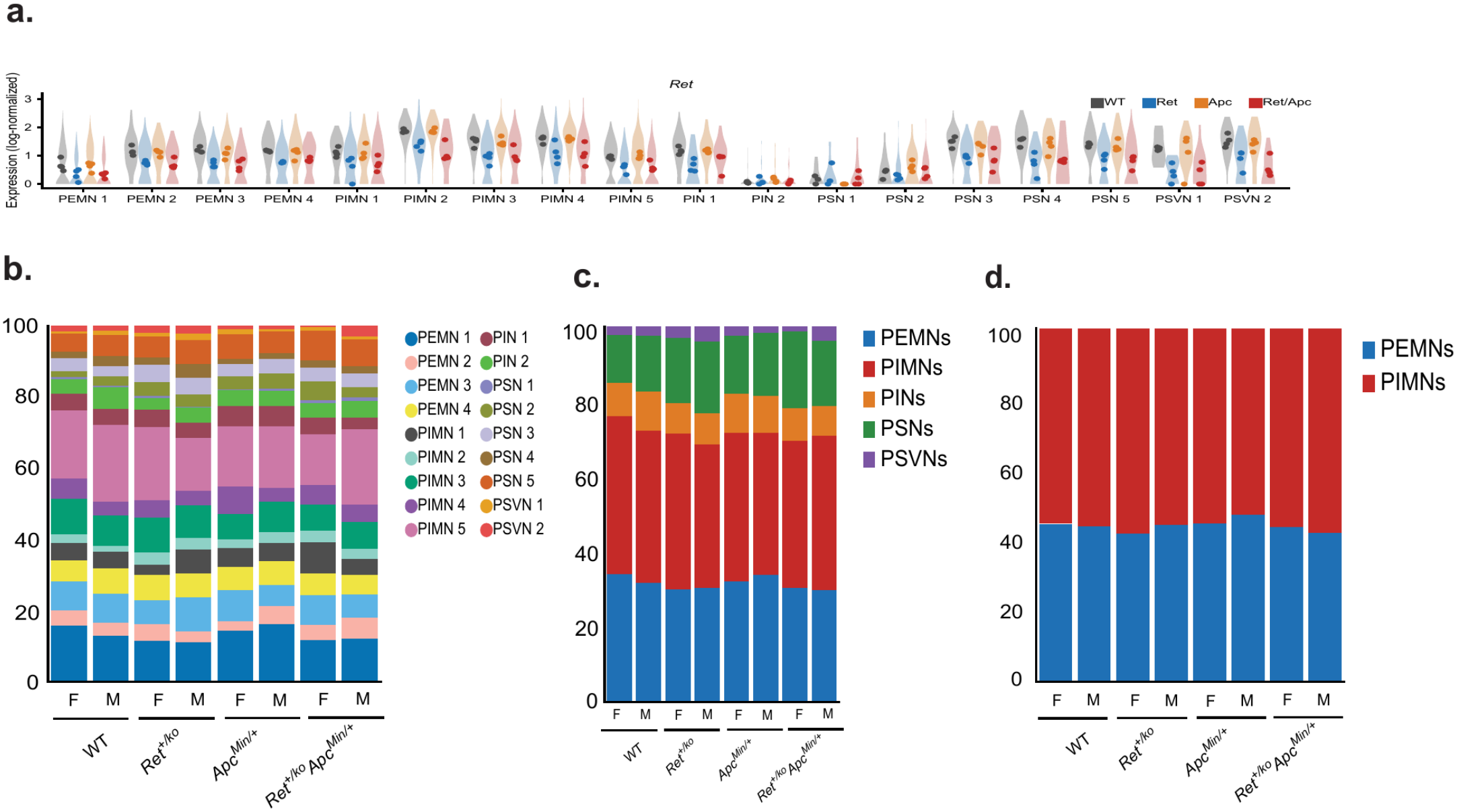
*Ret* expression per subtype, and neuronal composition by genotype and sex. **(a)** *Ret* expression (log-normalized) in each of the 18 neuronal subtypes, split by genotype; violins show all nuclei and points the per-sample means. The reduction in *Ret*^+/ko^ and *Ret*^+/ko^*Apc*^Min/+^ nuclei is present in every *Ret*-expressing subtype. **(b-d)** Neuronal composition by genotype and sex, as the percentage of neuronal nuclei in **(b)** each of the 18 subtypes, **(c)** each of the five canonical classes, and **(d)** the excitatory-to-inhibitory motor neuron split. F, female; M, male. With two hashed samples per genotype and sex, these comparisons are descriptive only.

## Notes

### Competing Interest Statement

The authors have declared no competing interest.

## REFERENCES

1. Mulligan LM. RET revisited: expanding the oncogenic portfolio. Nat Rev Cancer. 2014;14(3):173–86. doi: 10.1038/nrc3680. PubMed PMID: 24561444.

2. Taraviras S, Marcos-Gutierrez CV, Durbec P, Jani H, Grigoriou M, Sukumaran M, Wang LC, Hynes M, Raisman G, Pachnis V. Signalling by the RET receptor tyrosine kinase and its role in the development of the mammalian enteric nervous system. Development. 1999;126(12):2785–97. doi: 10.1242/dev.126.12.2785. PubMed PMID: 10331988.

3. Heanue TA, Pachnis V. Enteric nervous system development and Hirschsprung’s disease: advances in genetic and stem cell studies. Nat Rev Neurosci. 2007;8(6):466–79. doi: 10.1038/nrn2137. PubMed PMID: 17514199.

4. Furness JB. The enteric nervous system and neurogastroenterology. Nat Rev Gastroenterol Hepatol. 2012;9(5):286–94. doi: 10.1038/nrgastro.2012.32. PubMed PMID: 22392290.

5. Muller PA, Koscsó B, Rajani GM, Stevanovic K, Berres M-L, Hashimoto D, Mortha A, Leboeuf M, Li X-M, Mucida D, Stanley ER, Dahan S, Margolis KG, Gershon MD, Merad M, Bogunovic M. Crosstalk between muscularis macrophages and enteric neurons regulates gastrointestinal motility. Cell. 2014;158(2):300–13. doi: 10.1016/j.cell.2014.04.050. PubMed PMID: 25036630.

6. Klose CSN, Mahlakõiv T, Moeller JB, Rankin LC, Flamar A-L, Kabata H, Monticelli LA, Moriyama S, Putzel GG, Rakhilin N, Shen X, Kostenis E, König GM, Senda T, Carpenter D, Farber DL, Artis D. The neuropeptide neuromedin U stimulates innate lymphoid cells and type 2 inflammation. Nature. 2017;549(7671):282–6. doi: 10.1038/nature23676. PubMed PMID: 28869965.

7. Edery P, Lyonnet S, Mulligan LM, Pelet A, Dow E, Abel L, Holder S, Nihoul-Fékété C, Ponder BA, Munnich A. Mutations of the RET proto-oncogene in Hirschsprung’s disease. Nature. 1994;367(6461):378–80. doi: 10.1038/367378a0. PubMed PMID: 8114939.

8. Romeo G, Ronchetto P, Luo Y, Barone V, Seri M, Ceccherini I, Pasini B, Bocciardi R, Lerone M, Kääriäinen H. Point mutations affecting the tyrosine kinase domain of the RET proto-oncogene in Hirschsprung’s disease. Nature. 1994;367(6461):377–8. doi: 10.1038/367377a0. PubMed PMID: 8114938.

9. Emison ES, McCallion AS, Kashuk CS, Bush RT, Grice E, Lin S, Portnoy ME, Cutler DJ, Green ED, Chakravarti A. A common sex-dependent mutation in a RET enhancer underlies Hirschsprung disease risk. Nature. 2005;434(7035):857–63. doi: 10.1038/nature03467. PubMed PMID: 15829955.

10. Chatterjee S, Kapoor A, Akiyama JA, Auer DR, Lee D, Gabriel S, Berrios C, Pennacchio LA, Chakravarti A. Enhancer Variants Synergistically Drive Dysfunction of a Gene Regulatory Network In Hirschsprung Disease. Cell. 2016;167(2):355–68 e10. Epub 20160929. doi: 10.1016/j.cell.2016.09.005. PubMed PMID: 27693352; PMCID: PMC5113733.

11. Chatterjee S, Fries LE, Yaacov O, Hu N, Berk-Rauch HE, Chakravarti A. RET enhancer haplotype-dependent remodeling of the human fetal gut development program. PLoS Genet. 2023;19(11):e1011030. Epub 20231110. doi: 10.1371/journal.pgen.1011030. PubMed PMID: 37948459; PMCID: PMC10664930.

12. Amiel J, Sproat-Emison E, Garcia-Barcelo M, Lantieri F, Burzynski G, Borrego S, Pelet A, Arnold S, Miao X, Griseri P, Brooks AS, Antinolo G, de Pontual L, Clement-Ziza M, Munnich A, Kashuk C, West K, Wong KKY, Lyonnet S, Chakravarti A, Tam PKH, Ceccherini I, Hofstra RMW, Fernandez R. Hirschsprung disease, associated syndromes and genetics: a review. J Med Genet. 2008;45(1):1–14. doi: 10.1136/jmg.2007.053959. PubMed PMID: 17965226.

13. Tilghman JM, Ling AY, Turner TN, Sosa MX, Krumm N, Chatterjee S, Kapoor A, Coe BP, Nguyen KH, Gupta N, Gabriel S, Eichler EE, Berrios C, Chakravarti A. Molecular Genetic Anatomy and Risk Profile of Hirschsprung’s Disease. N Engl J Med. 2019;380(15):1421–32. doi: 10.1056/NEJMoa1706594. PubMed PMID: 30970187; PMCID: PMC6596298.

14. Durbec PL, Larsson-Blomberg LB, Schuchardt A, Costantini F, Pachnis V. Common origin and developmental dependence on c-ret of subsets of enteric and sympathetic neuroblasts. Development. 1996;122(1):349–58. doi: 10.1242/dev.122.1.349. PubMed PMID: 8565847.

15. Golden JP, DeMaro JA, Osborne PA, Milbrandt J, Johnson EM. Expression of neurturin, GDNF, and GDNF family-receptor mRNA in the developing and mature mouse. Exp Neurol. 1999;158(2):504–28. doi: 10.1006/exnr.1999.7127. PubMed PMID: 10415156.

16. Gianino S, Grider JR, Cresswell J, Enomoto H, Heuckeroth RO. GDNF availability determines enteric neuron number by controlling precursor proliferation. Development. 2003;130(10):2187–98. doi: 10.1242/dev.00433. PubMed PMID: 12668632.

17. Natarajan D, Marcos-Gutierrez C, Pachnis V, de Graaff E. Requirement of signalling by receptor tyrosine kinase RET for the directed migration of enteric nervous system progenitor cells during mammalian embryogenesis. Development. 2002;129(22):5151–60. doi: 10.1242/dev.129.22.5151. PubMed PMID: 12399307.

18. Young HM, Hearn CJ, Farlie PG, Canty AJ, Thomas PQ, Newgreen DF. GDNF is a chemoattractant for enteric neural cells. Dev Biol. 2001;229(2):503–16. doi: 10.1006/dbio.2000.0100. PubMed PMID: 11150245.

19. Schuchardt A, D’Agati V, Larsson-Blomberg L, Costantini F, Pachnis V. Defects in the kidney and enteric nervous system of mice lacking the tyrosine kinase receptor Ret. Nature. 1994;367(6461):380–3. doi: 10.1038/367380a0. PubMed PMID: 8114940.

20. Uesaka T, Nagashimada M, Yonemura S, Enomoto H. Diminished Ret expression compromises neuronal survival in the colon and causes intestinal aganglionosis in mice. J Clin Invest. 2008;118(5):1890–8. doi: 10.1172/JCI34425. PubMed PMID: 18414682; PMCID: PMC2293334.

21. Uesaka T, Enomoto H. Neural precursor death is central to the pathogenesis of intestinal aganglionosis in Ret hypomorphic mice. J Neurosci. 2010;30(15):5211–8. doi: 10.1523/JNEUROSCI.6244-09.2010. PubMed PMID: 20392943; PMCID: PMC6632751.

22. Grieco M, Santoro M, Berlingieri MT, Melillo RM, Donghi R, Bongarzone I, Pierotti MA, Della Porta G, Fusco A, Vecchio G. PTC is a novel rearranged form of the ret proto-oncogene and is frequently detected in vivo in human thyroid papillary carcinomas. Cell. 1990;60(4):557–63. doi: 10.1016/0092-8674(90)90659-3. PubMed PMID: 2406025.

23. Mulligan LM, Kwok JB, Healey CS, Elsdon MJ, Eng C, Gardner E, Love DR, Mole SE, Moore JK, Papi L. Germ-line mutations of the RET proto-oncogene in multiple endocrine neoplasia type 2A. Nature. 1993;363(6428):458–60. doi: 10.1038/363458a0. PubMed PMID: 8099202.

24. Hofstra RM, Landsvater RM, Ceccherini I, Stulp RP, Stelwagen T, Luo Y, Pasini B, Höppener JW, van Amstel HK, Romeo G. A mutation in the RET proto-oncogene associated with multiple endocrine neoplasia type 2B and sporadic medullary thyroid carcinoma. Nature. 1994;367(6461):375–6. doi: 10.1038/367375a0. PubMed PMID: 7906866.

25. Draht MX, Smits KM, Tournier B, Jooste V, Chapusot C, Carvalho B, Cleven AH, Derks S, Wouters KA, Belt EJ, Stockmann HB, Bril H, Weijenberg MP, van den Brandt PA, de Bruine AP, Herman JG, Meijer GA, Piard F, Melotte V, van Engeland M. Promoter CpG island methylation of RET predicts poor prognosis in stage II colorectal cancer patients. Mol Oncol. 2014;8(3):679–88. Epub 20140202. doi: 10.1016/j.molonc.2014.01.011. PubMed PMID: 24560444; PMCID: PMC5528631.

26. Luo Y, Tsuchiya KD, Il Park D, Fausel R, Kanngurn S, Welcsh P, Dzieciatkowski S, Wang J, Grady WM. RET is a potential tumor suppressor gene in colorectal cancer. Oncogene. 2013;32(16):2037–47. Epub 20120702. doi: 10.1038/onc.2012.225. PubMed PMID: 22751117; PMCID: PMC3465636.

27. Koester ST, Li N, Dey N. RET is a sex-biased regulator of intestinal tumorigenesis. Front Gastroenterol (Lausanne). 2023;2. Epub 20240116. doi: 10.3389/fgstr.2023.1323471. PubMed PMID: 39148929; PMCID: PMC11326521.

28. Moser AR, Pitot HC, Dove WF. A dominant mutation that predisposes to multiple intestinal neoplasia in the mouse. Science. 1990;247(4940):322–4. doi: 10.1126/science.2296722. PubMed PMID: 2296722.

29. Su LK, Kinzler KW, Vogelstein B, Preisinger AC, Moser AR, Luongo C, Gould KA, Dove WF. Multiple intestinal neoplasia caused by a mutation in the murine homolog of the APC gene. Science. 1992;256(5057):668–70. doi: 10.1126/science.1350108. PubMed PMID: 1350108.

30. Levy DB, Smith KJ, Beazer-Barclay Y, Hamilton SR, Vogelstein B, Kinzler KW. Inactivation of both APC alleles in human and mouse tumors. Cancer Res. 1994;54(22):5953–8. PubMed PMID: 7954428.

31. Fodde R, Smits R, Clevers H. APC, signal transduction and genetic instability in colorectal cancer. Nat Rev Cancer. 2001;1(1):55–67. doi: 10.1038/35094067. PubMed PMID: 11900252.

32. Fine RD, Chubaryov R, Fu M, Grullon G, Chakravarti A. Joint disruption of Ret and Ednrb transcription shifts cell fate trajectories in the enteric nervous system in Hirschsprung disease. Proc Natl Acad Sci U S A. 2025;122(43):e2507062122. Epub 20251021. doi: 10.1073/pnas.2507062122. PubMed PMID: 41118220; PMCID: PMC12582274.

33. Carrasquillo MM, McCallion AS, Puffenberger EG, Kashuk CS, Nouri N, Chakravarti A. Genome-wide association study and mouse model identify interaction between RET and EDNRB pathways in Hirschsprung disease. Nat Genet. 2002;32(2):237–44. doi: 10.1038/ng998. PubMed PMID: 12355085.

34. McCallion AS, Stames E, Conlon RA, Chakravarti A. Phenotype variation in two-locus mouse models of Hirschsprung disease: tissue-specific interaction between Ret and Ednrb. Proc Natl Acad Sci U S A. 2003;100(4):1826–31. doi: 10.1073/pnas.0337540100. PubMed PMID: 12574515.

35. Zhu P, Lu T, Chen Z, Liu B, Fan D, Li C, Wu J, He L, Zhu X, Du Y, Tian Y, Fan Z. 5-hydroxytryptamine produced by enteric serotonergic neurons initiates colorectal cancer stem cell self-renewal and tumorigenesis. Neuron. 2022;110(14):2268–82 e4. Epub 20220512. doi: 10.1016/j.neuron.2022.04.024. PubMed PMID: 35550066.

36. Vaes N, Schonkeren SL, Rademakers G, Holland AM, Koch A, Gijbels MJ, Keulers TG, de Wit M, Moonen L, Van der Meer JRM, van den Boezem E, Wolfs T, Threadgill DW, Demmers J, Fijneman RJA, Jimenez CR, Vanden Berghe P, Smits KM, Rouschop KMA, Boesmans W, Hofstra RMW, Melotte V. Loss of enteric neuronal Ndrg4 promotes colorectal cancer via increased release of Nid1 and Fbln2. EMBO Rep. 2021;22(6):e51913. Epub 20210423. doi: 10.15252/embr.202051913. PubMed PMID: 33890711; PMCID: PMC8183412.

37. Schonkeren SL, Thijssen MS, Vaes N, Boesmans W, Melotte V. The Emerging Role of Nerves and Glia in Colorectal Cancer. Cancers (Basel). 2021;13(1). Epub 20210105. doi: 10.3390/cancers13010152. PubMed PMID: 33466373; PMCID: PMC7796331.

38. Zahalka AH, Frenette PS. Nerves in cancer. Nat Rev Cancer. 2020;20(3):143–57. doi: 10.1038/s41568-019-0237-2. PubMed PMID: 31974491.

39. Zeisel A, Hochgerner H, Lonnerberg P, Johnsson A, Memic F, van der Zwan J, Haring M, Braun E, Borm LE, La Manno G, Codeluppi S, Furlan A, Lee K, Skene N, Harris KD, Hjerling-Leffler J, Arenas E, Ernfors P, Marklund U, Linnarsson S. Molecular Architecture of the Mouse Nervous System. Cell. 2018;174(4):999–1014 e22. doi: 10.1016/j.cell.2018.06.021. PubMed PMID: 30096314; PMCID: PMC6086934.

40. Drokhlyansky E, Smillie CS, Van Wittenberghe N, Ericsson M, Griffin GK, Eraslan G, Dionne D, Cuoco MS, Goder-Reiser MN, Sharova T, Kuksenko O, Aguirre AJ, Boland GM, Graham D, Rozenblatt-Rosen O, Xavier RJ, Regev A. The Human and Mouse Enteric Nervous System at Single-Cell Resolution. Cell. 2020;182(6):1606–22 e23. Epub 20200903. doi: 10.1016/j.cell.2020.08.003. PubMed PMID: 32888429; PMCID: PMC8358727.

41. May-Zhang AA, Tycksen E, Southard-Smith AN, Deal KK, Benthal JT, Buehler DP, Adam M, Simmons AJ, Monaghan JR, Matlock BK, Flaherty DK, Potter SS, Lau KS, Southard-Smith EM. Combinatorial Transcriptional Profiling of Mouse and Human Enteric Neurons Identifies Shared and Disparate Subtypes In Situ. Gastroenterology. 2021;160(3):755–70 e26. Epub 20200930. doi: 10.1053/j.gastro.2020.09.032. PubMed PMID: 33010250; PMCID: PMC7878294.

42. Tan P, Jaiswal A, Murphy SP, Brown EM, Wheeler H, Su C-W, Finan EP, Jasso GJ, Shi HN, Graham DB, Delorey TM, Deguine J, Xavier RJ. Regional encoding of enteric nervous system responses to microbiota and type 2 inflammation. Science. 2025;390(6772):eadr3545. doi: 10.1126/science.adr3545. PubMed PMID: 41166460.

43. Stoeckius M, Zheng S, Houck-Loomis B, Hao S, Yeung BZ, Mauck WM, Smibert P, Satija R. Cell Hashing with barcoded antibodies enables multiplexing and doublet detection for single cell genomics. Genome Biol. 2018;19(1):224. doi: 10.1186/s13059-018-1603-1. PubMed PMID: 30567574.

44. Zhan X, Cao M, Yoo AS, Zhang Z, Chen L, Crabtree GR, Wu JI. Generation of BAF53b-Cre transgenic mice with pan-neuronal Cre activities. Genesis. 2015;53(7):440–8. Epub 20150623. doi: 10.1002/dvg.22866. PubMed PMID: 26077106; PMCID: PMC4514543.

45. Mo A, Mukamel EA, Davis FP, Luo C, Henry GL, Picard S, Urich MA, Nery JR, Sejnowski TJ, Lister R, Eddy SR, Ecker JR, Nathans J. Epigenomic Signatures of Neuronal Diversity in the Mammalian Brain. Neuron. 2015;86(6):1369–84. doi: 10.1016/j.neuron.2015.05.018. PubMed PMID: 26087164; PMCID: PMC4499463.

46. Shepherd A, Feinstein L, Sabel S, Rastelli D, Mezhibovsky E, Matthews L, Muppirala A, Robinson A, Sharma KR, ElSeht A, Zeve D, Breault DT, Gershon MD, Rao M. RET Signaling Persists in the Adult Intestine and Stimulates Motility by Limiting PYY Release From Enteroendocrine Cells. Gastroenterology. 2024;166(3):437–49. Epub 20231121. doi: 10.1053/j.gastro.2023.11.020. PubMed PMID: 37995867; PMCID: PMC10922887.

47. Preitner N, Quan J, Nowakowski DW, Hancock ML, Shi J, Tcherkezian J, Young-Pearse TL, Flanagan JG. APC is an RNA-binding protein, and its interactome provides a link to neural development and microtubule assembly. Cell. 2014;158(2):368–82. doi: 10.1016/j.cell.2014.05.042. PubMed PMID: 25036633.

48. Mohn JL, Alexander J, Pirone A, Palka CD, Lee SY, Mebane L, Haydon PG, Jacob MH. Adenomatous polyposis coli protein deletion leads to cognitive and autism-like disabilities. Mol Psychiatry. 2014;19(10):1133–42. doi: 10.1038/mp.2014.61. PubMed PMID: 24934177.

49. Bakken TE, Hodge RD, Miller JA, Yao Z, Nguyen TN, Aevermann B, Barkan E, Bertagnolli D, Casper T, Dee N, Garren E, Goldy J, Graybuck LT, Kroll M, Lasken RS, Lathia K, Parry S, Rimorin C, Scheuermann RH, Schork NJ, Shehata SI, Tieu M, Phillips JW, Bernard A, Smith KA, Zeng H, Lein ES, Tasic B. Single-nucleus and single-cell transcriptomes compared in matched cortical cell types. PLoS One. 2018;13(12):e0209648. doi: 10.1371/journal.pone.0209648. PubMed PMID: 30586455.

50. Martin BK, Qiu C, Nichols E, Phung M, Green-Gladden R, Srivatsan S, Blecher-Gonen R, Beliveau BJ, Trapnell C, Cao J, Shendure J. Optimized single-nucleus transcriptional profiling by combinatorial indexing. Nat Protoc. 2023;18(1):188–207. Epub 20221019. doi: 10.1038/s41596-022-00752-0. PubMed PMID: 36261634; PMCID: PMC9839601.

51. Fleming SJ, Chaffin MD, Arduini A, Akkad A-D, Banks E, Marioni JC, Philippakis AA, Ellinor PT, Babadi M. Unsupervised removal of systematic background noise from droplet-based single-cell experiments using CellBender. Nat Methods. 2023;20(9):1323–35. doi: 10.1038/s41592-023-01943-7. PubMed PMID: 37550580.

52. Wolock SL, Lopez R, Klein AM. Scrublet: Computational Identification of Cell Doublets in Single-Cell Transcriptomic Data. Cell Syst. 2019;8(4):281–91.e9. doi: 10.1016/j.cels.2018.11.005. PubMed PMID: 30954476.

53. Wolf FA, Angerer P, Theis FJ. SCANPY: large-scale single-cell gene expression data analysis. Genome Biol. 2018;19(1):15. doi: 10.1186/s13059-017-1382-0. PubMed PMID: 29409532.

54. Traag VA, Waltman L, van Eck NJ. From Louvain to Leiden: guaranteeing well-connected communities. Sci Rep. 2019;9(1):5233. doi: 10.1038/s41598-019-41695-z. PubMed PMID: 30914743.

55. Korsunsky I, Millard N, Fan J, Slowikowski K, Zhang F, Wei K, Baglaenko Y, Brenner M, Loh P-R, Raychaudhuri S. Fast, sensitive and accurate integration of single-cell data with Harmony. Nat Methods. 2019;16(12):1289–96. doi: 10.1038/s41592-019-0619-0. PubMed PMID: 31740819.

56. Robinson MD, McCarthy DJ, Smyth GK. edgeR: a Bioconductor package for differential expression analysis of digital gene expression data. Bioinformatics. 2010;26(1):139–40. doi: 10.1093/bioinformatics/btp616. PubMed PMID: 19910308.

57. Muzellec B, Teleńczuk M, Cabeli V, Andreux M. PyDESeq2: a python package for bulk RNA-seq differential expression analysis. Bioinformatics. 2023;39(9). doi: 10.1093/bioinformatics/btad547. PubMed PMID: 37669147.

58. Love MI, Huber W, Anders S. Moderated estimation of fold change and dispersion for RNA-seq data with DESeq2. Genome Biol. 2014;15(12):550. doi: 10.1186/s13059-014-0550-8. PubMed PMID: 25516281.

59. McCarthy DJ, Smyth GK. Testing significance relative to a fold-change threshold is a TREAT. Bioinformatics. 2009;25(6):765–71. doi: 10.1093/bioinformatics/btp053. PubMed PMID: 19176553.

60. Ritchie ME, Phipson B, Wu D, Hu Y, Law CW, Shi W, Smyth GK. limma powers differential expression analyses for RNA-sequencing and microarray studies. Nucleic Acids Res. 2015;43(7):e47. doi: 10.1093/nar/gkv007. PubMed PMID: 25605792.

61. Law CW, Chen Y, Shi W, Smyth GK. voom: Precision weights unlock linear model analysis tools for RNA-seq read counts. Genome Biol. 2014;15(2):R29. doi: 10.1186/gb-2014-15-2-r29. PubMed PMID: 24485249.

